# Phosphorylation of SNX27 in the β2-β3 loop of the PDZ domain regulates OTULIN/VPS26 complex assembly and cargo trafficking

**DOI:** 10.64898/2026.12.21.775809

**Authors:** Lingrui Zhang, Qian Guo, Christiana Lowis, Xuan Ling Hilary Yong, Jing Zhi Anson Tan, Mark E. Graham, Zhe Yang, Rohan D. Teasdale, Jocelyn Widagdo, Brett M. Collins, Victor Anggono

**Affiliations:** Clem Jones Centre for Ageing Dementia Research, Queensland Brain Institute, Faculty of Health, Medicine and Behavioural Sciences, The University of Queensland, Brisbane, Australia; NHMRC Centre for Research Excellence in Mechanisms in NeuroDegeneration – Alzheimer’s Disease (MIND-AD CRE), Brisbane, Australia; Institute for Molecular Bioscience, The University of Queensland, Brisbane, Australia; Synapse Proteomics, Children’s Medical Research Institute, The University of Sydney, Westmead, Australia; School of Biomedical Sciences, Faculty of Health, Medicine and Behavioural Sciences, The University of Queensland, Brisbane, Australia

**Keywords:** endosomes, endosomal recycling, phosphorylation, retromer, sorting nexins

## Abstract

Endosomal recycling maintains cellular homeostasis through the coordinated recognition of internalized cargoes and assembly of trafficking machinery that returns proteins to the plasma membrane. Sorting nexin 27 (SNX27) is a key adaptor that couples PDZ (PSD-95/Dlg/ZO1) domain-mediated cargo recognition to retromer-dependent recycling via its interaction with the retromer subunit VPS26. In contrast, the deubiquitinase OTULIN negatively regulates this pathway by disrupting SNX27 binding to VPS26 and cargo molecules. How SNX27 association with these opposing partners is regulated remains unclear. Here, we identify phosphorylation of Ser-62 within the β2-β3 loop of the SNX27 PDZ domain as a regulatory mechanism controlling partner association and cargo recycling. We show that SNX27 is phosphorylated at Ser-62 *in vitro* and that endogenous Ser-62 phosphorylation increases following neuronal stimulation and contextual fear conditioning in mice. Phosphorylation-state mutants revealed differential effects on SNX27 interactions with VPS26 and OTULIN, indicating that modification of this site influences assembly of SNX27-containing trafficking complexes. Functionally, disruption of Ser-62 phosphorylation impaired recycling and activity-dependent surface delivery of GluN2A-containing NMDA receptors in neurons and reduced recycling of the known cargoes ASCT2 and GLUT1 in non-neuronal cells. Moreover, a disease-associated Q60P variant within the β2-β3 loop reduced Ser-62 phosphorylation, disrupted partner binding, and impaired receptor recycling, highlighting the broader functional importance of this region. Together, these findings identify the conserved β2-β3 loop of the SNX27 PDZ domain as a regulatory element linking activity-dependent phosphorylation to endosomal cargo trafficking.

**Significance Statement:** The maintenance of cellular homeostasis relies on efficient recycling systems to return important transmembrane receptors and transporters to the cell surface. We discovered that an important adaptor molecule that couples cargo molecules with the retromer recycling complex, called sorting nexin 27 (SNX27), undergoes post-translational phosphorylation at Ser-62 within its PDZ domain. This modification controls the differential interactions between SNX27 and VPS26 or OTULIN, therefore promoting or inhibiting cargo recycling, respectively. In nerve cells, this process supports the recycling of NMDA-type glutamate receptors. A missense variant associated with severe epilepsy decreases Ser-62 phosphorylation, disrupts partner binding, and impairs receptor recycling. These findings reveal a new mechanism that helps cells dynamically regulate protein trafficking in response to activity.

## Introduction

Endosomal recycling maintains the composition of the plasma membrane by retrieving internalized transmembrane proteins from endosomes and returning them to the cell surface, thereby preventing their entry into lysosomal degradative pathways. The balance between recycling and degradation is essential for cellular homeostasis and enables cells to rapidly adapt to changing physiological demands (1). Sorting nexin 27 (SNX27) is a central adaptor protein that recognizes cargo proteins and links them to the retromer complex (2–5). Through its N-terminal PDZ (PSD-95/Dlg/ZO1) domain, SNX27 recognizes a broad range of transmembrane cargo proteins containing C-terminal PDZ-binding motif (PDZbm) (5–7), including β2-adrenoreceptor (8), glutamine transporter ASCT2 (alanine-, serine-, cysteine-preferring transporter 2) (9), glucose transporter 1 (GLUT1) (2), as well as neuronal receptors and ion channels that are highly expressed in the brain, such as the *N-*methyl-*D*-aspartate (NMDA) (10–12), α-amino-3-hydroxy-5-methyl-4-isoxazole propionic acid (AMPA) (13–16) and serotonin receptors (17), and potassium channels (18). The highly coordinated trafficking of both AMPA and NMDA glutamate receptors and their abundance at synapses are major molecular determinants of neuronal plasticity, such as long-term potentiation (LTP), a cellular correlate of learning and memory (19–21).

*Snx27* knockout (KO) mice exhibit profound postnatal growth retardation and premature lethality (12, 15). Given the predominant expression of SNX27 in the brain (22), genetic deletion of *Snx27* causes abnormal accumulation of cerebrospinal fluid in the lateral ventricles (hydrocephalus) due to impaired Notch signaling (23). Additionally, *Snx27*-deficient mice also display deficits in LTP, learning, and memory due to a marked reduction in synaptic AMPA and NMDA receptors (24). In contrast, overexpression of SNX27 in neurons promotes excitatory synaptic transmission and plasticity, and rescues synaptic and cognitive deficits in a mouse model of Down’s syndrome (24, 25). Consistent with these important cellular roles of SNX27 in the brain, several missense and frameshift variants in *SNX27* are associated with severe neurodevelopmental disorders characterized by developmental delay, intellectual disability, motor abnormalities and epilepsy (26–28).

The affinity of SNX27 binding to cargo proteins can be modulated by its association with functionally opposing regulatory partners. The PDZ domain of SNX27 contains a unique β3-β4 hairpin loop that directly interacts with the retromer component VPS26 (4). This interaction allosterically enhances SNX27 binding to its cargo molecules (4, 7), promoting the assembly of an efficient SNX27-retromer-cargo recycling complex. On the other hand, SNX27 also binds the Met1-linked ubiquitin-specific deubiquitinating enzyme OTULIN (OTU deubiquitinase with linear linkages specificity), which negatively regulates SNX27 function (29). OTULIN contains a C-terminal PDZbm that inserts into the canonical cargo-binding site in the SNX27 PDZ domain. In addition, OTULIN binds the same β3-β4 loop that overlaps with the VPS26-binding region. Consequently, this bipartite interaction competes with cargo loading and VPS26 recruitment, thereby antagonizing SNX27-retromer-dependent cargo recycling (29). Whether mechanisms exist to regulate the differential binding of SNX27 to VPS26 and OTULIN remains unknown.

Protein phosphorylation provides a rapid means of altering protein interactions and membrane-trafficking pathways. Phosphorylation of serine or threonine residues at the (−3) and/or (−5) positions upstream of PDZbm can strengthen SNX27 cargo-binding affinity through the formation of an “electrostatic clamp” (7). For example, phosphorylation of the GluN2A subunit of NMDA receptors (NMDARs) by the calcium (Ca^2+^)/calmodulin-dependent kinase IIα (CaMKIIα) at Ser-1459 (corresponding to the −5 position) enhances SNX27 binding, which in turn supports the recycling of NMDARs to the neuronal surface during synaptic potentiation (11). Reciprocal phosphorylation on SNX27 itself has also been reported to influence cargo binding. SNX27 phosphorylation on Ser-51 in the PDZ domain, adjacent to the canonical cargo-binding pocket, reduces binding and inhibits endocytic recycling of several cargo molecules during cellular stress (30, 31). We hypothesize that a similar mechanism, involving the phosphorylation of SNX27, directly regulates its association with regulatory partners such as OTULIN and VPS26.

## Results

### Identification and characterization of SNX27 phosphorylation at Ser-62

CaMKIIα is an abundant protein kinase that is activated following heightened neuronal activity and is crucial for synaptic plasticity, learning and memory (32, 33). During synaptic potentiation, CaMKIIα phosphorylates the GluN2A subunit and promotes the recycling and surface delivery of NMDARs through the SNX27-retromer complex (11). Given that CaMKIIα and the SNX27-retromer complex play essential roles in LTP (14–16, 24, 34, 35), we investigated whether CaMKIIα could interact with SNX27 in cells. We first performed pulldown assays from HEK293T cells expressing GST (glutathione S-transferase)-tagged SNX27 and GFP (green fluorescent protein)-tagged CaMKIIα, either full-length or the truncated kinase domain alone (tCaMKIIα). Both the full-length and isolated kinase domain co-precipitated with GST-SNX27, but not with GST alone (Fig. 1A). Next, we performed an *in vitro* kinase assay by incubating purified recombinant human SNX27 with increasing amounts of CaMKIIα in the presence or absence of Ca^2+^/calmodulin and assessed SNX27 phosphorylation by Phos-tag SDS-PAGE. The addition of CaMKIIα induced a dose-dependent increase in SNX27 phosphorylation, evident from the increased appearance of slower-migrating SNX27 bands on the Phos-tag gel (Fig. 1B and C). This mobility shift was not detected when Ca^2+^/calmodulin was omitted from the reaction or in the absence of CaMKIIα (Fig. 1B and C). These data suggest that CaMKIIα can interact with and phosphorylate SNX27 *in vitro*.

**Figure 1.**
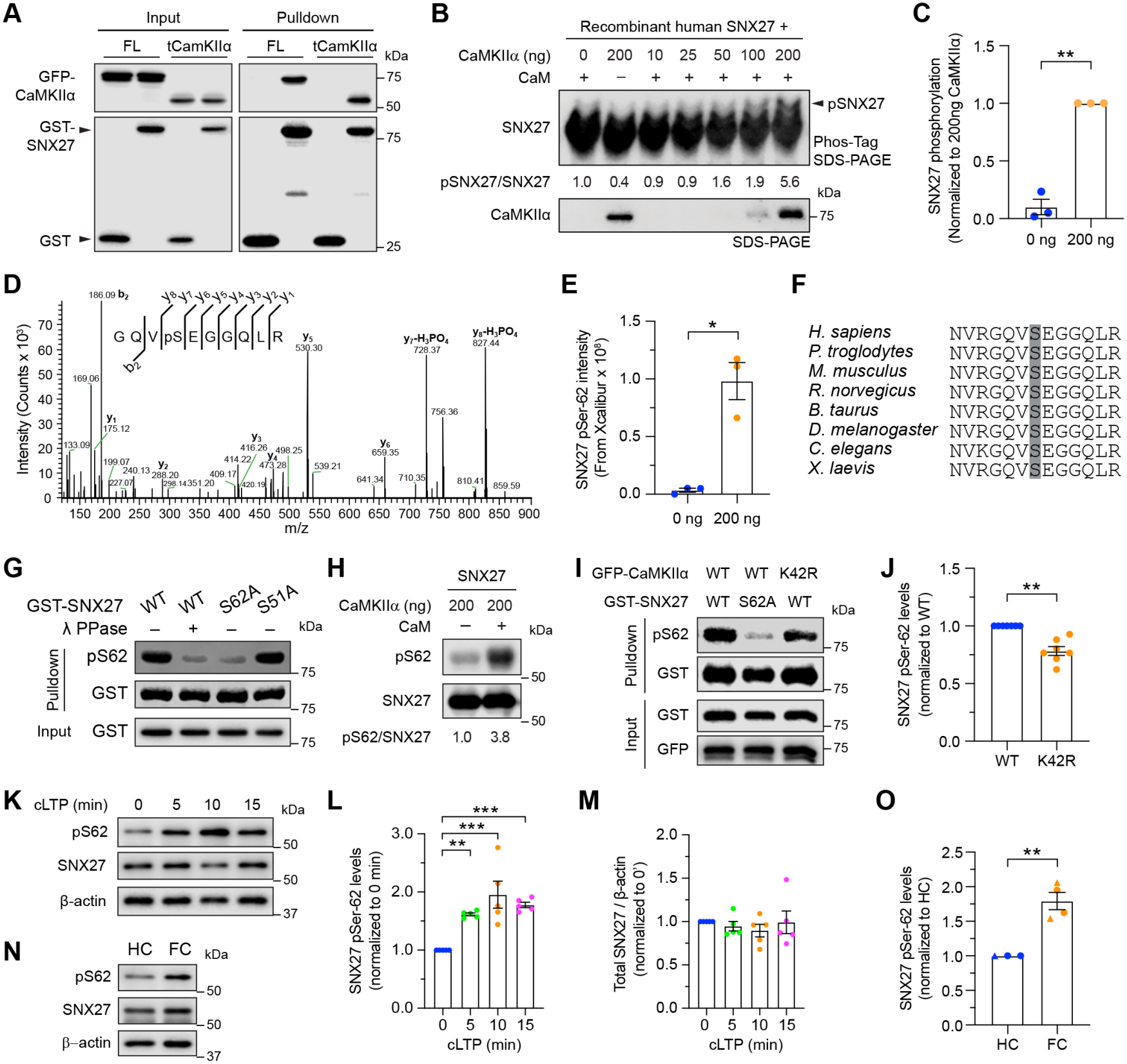
CaMKIIα interacts with and phosphorylates SNX27 on Ser-62 *in vitro* (A) GST pulldown experiment from HEK293T cells co-expressing GFP-CaMKIIα, either full-length (FL) or the kinase domain alone (tCamKIIα), and GST (empty vector) or GST-SNX27. Total lysates (input) and bound proteins (pulldown) were resolved on an SDS-PAGE gel and subjected to western blotting with specific antibodies against GFP and GST. (B) *In vitro* kinase assay of purified recombinant human SNX27 protein using increasing amounts of recombinant CaMKIIα (0-200 ng) in the presence or absence of Ca^2+^/CaM. Reaction products were analyzed by Phos-tag SDS-PAGE followed by western blotting using anti-SNX27 antibodies. To assess CaMKIIα levels in each reaction, standard SDS-PAGE was used for immunoblotting with a pan-CaMKII antibody. (C) Quantification of SNX27 phosphorylation levels in replicate *in vitro* kinase assays using 0 ng and 200 ng CaMKIIα. The levels of phosphorylated/total SNX27 relative to the 200 ng CaMKIIα were quantified for each replicate (n = 3; from three independent experiments). Data represent the mean ± SEM. ∗∗p < 0.01 using a two-tailed paired t-test. (D) Representative mass spectra of SNX27 peptide (amino acids 59-68) phosphorylated at Ser-62. The position of the phosphorylation sites is indicated by the neutral loss of 98 Da (H_3_PO_4_) from y-ions larger than y6. (E) Quantification of SNX27 Ser-62 phosphorylation intensity (extracted ion chromatogram) across three biological replicates, shown in panel C, comparing 0 ng and 200 ng CaMKIIα conditions (n = 3; from three independent experiments). Data represent the mean ± SEM. ∗p < 0.05 using a two-tailed paired t-test. (F) Sequence alignments of SNX27 amino acids flanking Ser-62 (shaded) across different species. (G) Cell lysates from HEK293T cells expressing GST-SNX27, either wild-type (WT), S62A, or S51A phospho-deficient mutants, were immobilized onto GSH agarose beads (pulldown). In one of the WT groups, bound proteins were treated with λ-phosphatase. Total lysates (input) and bound proteins (pulldown) were resolved on an SDS-PAGE gel and subjected to western blotting with specific antibodies against SNX27 phospho-Ser-62 (pS62) and GST, respectively. GST-SNX27 in the pulldown fraction is shown as bands on a Coomassie blue-stained gel. (H) Recombinant human SNX27 was incubated with 200 ng of CaMKIIα in the presence or absence of calmodulin (CaM), followed by immunoblotting with SNX27 and pS62 antibodies. (I) Western blot analyses of cell lysates or GST pulldown fractions of HEK293T cells expressing GST-SNX27 (WT or S62A) and wild-type (WT) CaMKIIα or the K42R constitutively inactive mutant with pS62, GST, and GFP antibodies. (J) Quantification of SNX27 Ser-62 phosphorylation levels in cells expressing CaMKIIα WT and K42R (n = 3; from three independent experiments). Data represent the mean ± SEM. ∗∗p < 0.01 using a two-tailed paired t-test. (K) Primary cortical neurons at DIV15 were stimulated with glycine for 5 min (5’) and allowed to recover for a further 5 (10’) or 10 min (15’). The relative amounts of SNX27, pS62, and β-actin were assessed by western blotting. (L and M) Quantification of the levels of SNX27 Ser-62 phosphorylation (L) and total SNX27 protein abundance (M), normalized to the non-stimulated control group (0’). N = 5, from four independent experiments. Data represent the mean ± SEM. ∗∗p < 0.01, ∗∗∗p < 0.001 using one-way ANOVA with a Dunnett’s multiple comparison test. (N) Western blot analysis of hippocampal tissue lysates from control mice (home cage, HC) or those subjected to fear-conditioning (FC) with antibodies against SNX27, pS62, and β-actin. (O) Quantification of the levels of SNX27 Ser-62 phosphorylation in the mouse hippocampal lysates, normalized to the home-cage control group (HC, n = 3 animals: 2 females and 1male; FC, n = 4 animals: 2 females and 2 males). Data represent the mean ± SEM. ∗∗p < 0.01 using Welch’s t-test.

To identify the phosphorylation sites, we analyzed the *in vitro*-phosphorylated SNX27 by liquid chromatography coupled to tandem mass spectrometry (LC-MS/MS). A phosphopeptide containing phosphorylated Ser-62 (Ser-60 in the rodent Snx27 sequence) was reproducibly detected in samples incubated with CaMKIIα (Fig. 1D), with substantially greater abundance relative to reactions without the kinase (Fig. 1E). Sequence alignment showed that Ser-62 and the surrounding amino acids are highly conserved across multiple species (Fig. 1F), suggesting that this site may have an important physiological function.

To enable site-specific detection of this modification, we generated a phospho-specific antibody against SNX27 phospho-Ser-62 (pSer-62). The rabbit polyclonal antibodies preferentially recognized the phosphorylated antigen peptide over the non-phosphorylated SNX27 peptide (SI Appendix, Fig. S1A). When tested against cell lysates, we observed strong immunoreactivity of the pSer-62 phospho-antibodies on wild-type GST-SNX27 protein, which was markedly reduced when the samples were treated with λ-phosphatase or when the Ser-62 residue was mutated to alanine (S62A). In contrast, mutation of the previously characterized phosphorylation site, Ser-51 (S51A), had no effect (Fig. 1G). Furthermore, depletion of endogenous SNX27 in primary rat cortical neurons also reduced the pSer-62 signal (SI Appendix, Fig. S1B). Collectively, these results confirm the specificity of this antibody against phosphorylated SNX27 at Ser-62.

Next, we performed western blotting on the SNX27-CaMKIIα *in vitro* kinase reaction product. The pSer-62 antibodies detected an increase in SNX27 phosphorylation when incubated with CaMKIIα in the presence of the Ca^2+^/calmodulin complex (Fig. 1H). The pSer-62 antibodies could also detect phosphorylation of wild-type GST-SNX27 but not the S62A phospho-deficient mutant in HEK293T cells co-expressing GFP-CaMKIIα (Fig. 1I). Interestingly, we also observed a small but significant reduction in the SNX27 pSer-62 signal in cells expressing the GFP-CaMKIIα K42R mutant, which cannot bind ATP (Fig. 1I and J), confirming that the effect of CaMKIIα on SNX27 phosphorylation depends on its catalytic activity. These data also indicate that SNX27 is phosphorylated at a relatively high stoichiometry by other protein kinase(s) in HEK293T cells.

Finally, we investigated the dynamic regulation of SNX27 Ser-62 phosphorylation by first treating primary rat cortical neurons with 200 μM glycine to induce NMDAR-dependent chemical LTP (cLTP) (11, 36, 37). We observed significant increases in pSer-62 phosphorylation of endogenous SNX27 that persisted for 10 min after the initial 5 min of glycine treatment (Fig. 1K and L). Glycine stimulation did not alter total SNX27 protein levels in neurons (Fig. 1K and M). We also probed total hippocampal lysates collected from mice 30 min after they underwent contextual fear conditioning, a form of associative learning. We observed a robust increase in SNX27 pSer-62 levels in fear-conditioned mice of both sexes compared with those that remained in the home cage (Fig. 1N and O). Together, these data show that SNX27 phosphorylation at Ser-62 is dynamically regulated by neuronal activity *in vitro* and during associative learning *in vivo*.

### SNX27 phosphorylation at Ser-62 is required for efficient recycling of NMDARs

NMDARs mediate Ca^2+^ influx into the postsynaptic compartment, thereby activating Ca^2+^-dependent signaling pathways that underlie synaptic plasticity, learning, and memory (38, 39). During LTP, the GluN2A-containing NMDARs (GluN2A-NMDARs) are rapidly inserted into the neuronal plasma membrane (40–44), a process that depends on the SNX27-retromer complex (11). To investigate the functional relevance of SNX27 Ser-62 phosphorylation, we examined its role in regulating the expression of surface GluN2A-NMDARs in primary rat hippocampal neurons. Neurons co-expressing super-ecliptic pH-sensitive GFP (SEP)-tagged GluN2A and myc-SNX27 (either wild-type, the phospho-deficient S62A, or the phospho-mimetic S62D mutants) were incubated with anti-GFP antibodies, which recognize extracellular GFP, to label surface SEP-GluN2A-NMDARs. Under basal conditions, no significant differences in the levels of surface SEP-GluN2A were observed across genotypes (Fig. 2A and B). Next, we performed an antibody-feeding assay using GFP antibodies to quantify the extent of SEP-GluN2A recycling in live hippocampal neurons. Although we did not observe any significant differences in the amount of recycled SEP-GluN2A in neurons expressing the S62D phospho-mimetic mutant compared to those expressing wild-type myc-SNX27, the S62A phospho-deficient mutant caused a marked reduction in the level of NMDAR recycling back to the plasma membrane (Fig. 2C and D).

**Figure 2.**
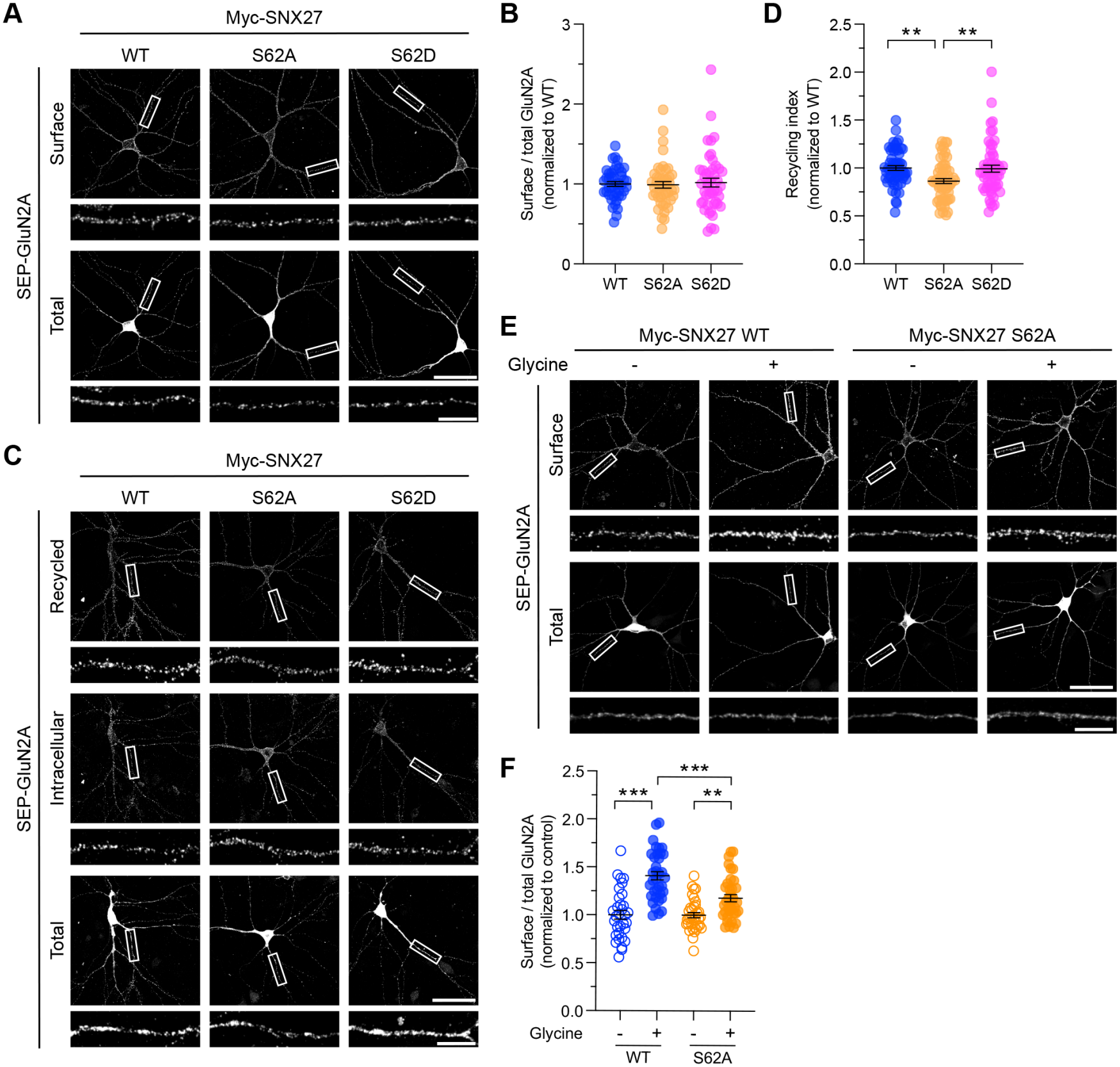
SNX27 Ser-62 phosphorylation regulates the recycling and activity-induced surface trafficking of GluN2A-NMDARs. (A) Phosphorylation of SNX27-Ser-62 does not regulate the steady-state GluN2A surface expression under basal conditions. Primary hippocampal neurons were transfected with plasmids encoding SEP-GluN2A and myc-SNX27 (either wild-type (WT), the phospho-deficient S62A, or the phospho-mimetic S62D mutant) at DIV13. Representative images of surface and total SEP-GluN2A in a neuron from each group, together with enlarged images of the boxed regions, are shown. Scale bars, 50 μm and 10 μm (enlarged images). (B) Quantification of the surface/total SEP-GluN2A ratio normalized to the value of neurons expressing myc-SNX27 WT. Data are presented as mean ± SEM (WT, n = 43 neurons; S62A, n = 45; S62D, n = 46; from three independent cultures). No statistical differences among groups after one-way ANOVA with Tukey’s multiple comparison test. (C) SNX27 S62A phospho-deficient mutant reduces the constitutive recycling of SEP-GluN2A. Transfected neurons were incubated with rabbit anti-GFP antibodies, and receptors were allowed to internalize for 30 min. Non-internalized SEP-GluN2A was blocked with anti-rabbit Fab fragments. Neurons were returned to 37°C for 30 min to allow internalized receptors to recycle to the plasma membrane. Scale bars, 50 μm and 10 μm (enlarged images). (D) Quantification of the SEP-GluN2A recycling index normalized to the value of neurons expressing myc-SNX27 WT. Data are presented as mean ± SEM (WT, n = 58 neurons; S62A, n = 58; S62D, n = 56; from four independent cultures). ∗∗p < 0.01 using one-way ANOVA with Tukey’s multiple comparison test. (E) Hippocampal neurons co-expressing SEP-GluN2A and myc-SNX27 variants were stimulated with glycine and subjected to an antibody-feeding assay. Representative images of surface and total SEP-GluN2A in a neuron from each group are shown. Scale bars, 50 μm and 10 μm (enlarged images). (F) Quantification of the surface/total SEP-GluN2A ratio normalized to the value of the respective unstimulated (-glycine) condition. Data represent mean ± SEM (WT-control, n = 32 neurons; WT-cLTP, n = 36; S62A-control, n = 36; S62A-cLTP, n = 37; from three independent cultures). ∗∗p < 0.01, ∗∗∗p < 0.001 using one-way ANOVA with Tukey’s multiple comparison test.

We next examined the role of SNX27 Ser-62 phosphorylation in regulating GluN2A membrane insertion during cLTP. As expected, glycine stimulation resulted in a rapid and significant increase in surface SEP-GluN2A in neurons expressing wild-type myc-SNX27 (Fig. 2E and F). In contrast, glycine-induced membrane insertion of SEP-GluN2A was largely suppressed in neurons expressing the S62A phospho-deficient mutant (Fig. 2E and F). Collectively, these results indicate that SNX27 Ser-62 phosphorylation is required for efficient recycling of GluN2A-NMDARs towards the neuronal plasma membrane under basal conditions and during synaptic potentiation.

### SNX27 phosphorylation at Ser-62 promotes cargo retrieval from the endo-lysosomes

SNX27 is enriched in early endosomes and regulates the recycling of diverse transmembrane cargo proteins across different cellular contexts (2, 5–7). To establish the general role of Ser-62 phosphorylation in controlling SNX27-dependent cargo sorting, we examined the trafficking of the ASCT2 glutamine transporter in SNX27 KO HeLa cells (9). Lentiviral-mediated re-expression of myc-SNX27 in these KO cells significantly enhanced the surface expression of endogenous ASCT2 (Fig. 3A and B), consistent with the established role of SNX27 in the trafficking of ASCT2 (9). The phospho-mimetic S62D mutant also restored surface ASCT2 to a level comparable to wild-type SNX27, whereas the phospho-deficient S62A mutant failed to do so (Fig. 3A and B). The total ASCT2 abundance did not differ significantly across the genotypes (Fig. 3A and C), suggesting that SNX27 phosphorylation at Ser-62 plays an important role in controlling ASCT2 trafficking in HeLa cells.

**Figure 3.**
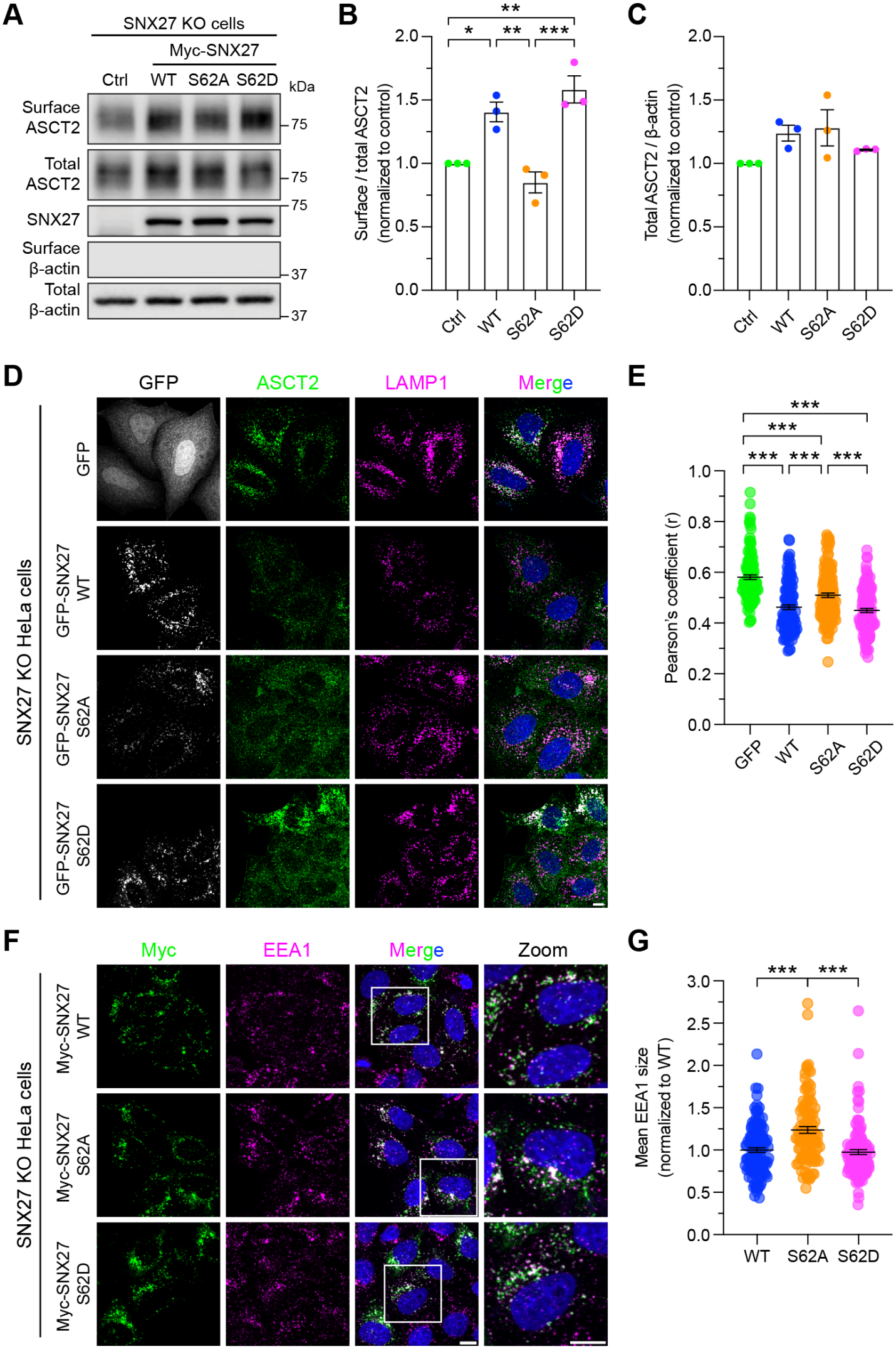
SNX27 Ser-62 phosphorylation regulates the endosomal recycling of the ASCT2 glutamine transporter. (A) SNX27 knockout (KO) HeLa cells were transduced with lentiviral particles expressing myc-SNX27 (either WT, S62A, or S62D). Surface biotinylation assays were performed 48 h later. The relative amounts of surface and total proteins were assessed by western blotting using specific antibodies against ASCT2, SNX27, and β-actin. (B and C) Quantification of the surface/total ratio of endogenous ASCT2 (B) and the total ASCT2/β-actin ratio (C). Data represent mean ± SEM of band intensities normalized to control cells (n = 3; from three independent experiments). ∗p < 0.05, ∗∗p < 0.01, ∗∗∗p < 0.001 using one-way ANOVA with Tukey’s multiple comparison test. (D) Representative confocal images of SNX27 KO HeLa cells re-expressing GFP (control) or GFP-SNX27 (either WT, S62A, or S62D), immunostained for GFP (gray), endogenous ASCT2 (green), and the late endosome marker LAMP1 (magenta). DAPI-stained nuclei are shown in blue. Scale bars,10 μm. (E) Quantification of ASCT2-LAMP1 colocalization using Pearson’s correlation coefficient (r) in each of the cells. Data are presented as mean ± SEM (GFP, n = 112 cells; WT, n = 118; S62A, n = 135; S62D, n = 119; from three independent cultures). ∗∗∗p < 0.001 using one-way ANOVA with a Tukey’s multiple comparison test. (F) Representative confocal images of SNX27 KO HeLa cells re-expressing myc-SNX27 variants, immunostained for the early endosome marker EEA1 (magenta) and myc (green). DAPI-stained nuclei are shown in blue. Scale bars, 10 μm. (G) Quantification of the average size of EEA1-positive puncta, normalized to the value of WT cells. Data are presented as mean ± SEM (WT, n = 122 cells; S62A, n = 101; and S62D, n = 117; from three independent cultures). ∗∗∗p < 0.001 using one-way ANOVA with Tukey’s multiple comparison test.

Defective SNX27-dependent recycling commonly results in cargo mis-sorting to lysosomes (2, 4, 9, 13, 45). Indeed, endogenous ASCT2 exhibited stronger localization in LAMP1-positive late endosomes in SNX27 KO HeLa cells expressing GFP alone relative to those that express GFP-SNX27 wild-type or the S62D phospho-mimetic mutant (Fig. 3D and E). In contrast, the S62A phospho-deficient mutant could only partially redirect ASCT2 endosomal sorting away from the late endosomes (Fig. 3D and E). We also observed a similar phenotype for the GLUT1 glucose transporter, another well-established SNX27 cargo (SI Appendix, Fig. S2), indicating that SNX27 Ser-62 phosphorylation contributes to the retrieval of multiple SNX27 cargoes from the endo-lysosomal pathway.

Because disruption of endosomal recycling machinery, including components of the SNX27-retromer pathway, is associated with aberrant enlargement of early endosomes (46–48), we next investigated the contribution of SNX27 Ser-62 phosphorylation in regulating the structure of EEA1-positive early endosomes. HeLa KO cells expressing myc-SNX27 S62A phospho-deficient mutant displayed significantly enlarged EEA1-positive endosomes compared with those expressing wild-type or the S62D phospho-mimetic mutant (Fig. 3F and G). Thus, the trafficking defects associated with defective Ser-62 phosphorylation were accompanied by altered morphology of early endosomes. These findings identify Ser-62 as a functionally important phosphorylation site for SNX27-mediated cargo sorting and endosomal dynamics across multiple cell types.

### Ser-62 phosphorylation differentially affects SNX27 binding to OTULIN and VPS26

We next sought to understand how Ser-62 regulates SNX27-dependent cargo trafficking. Ser-62 lies within the β2-β3 loop of the SNX27 PDZ domain, adjacent to the extended β3-β4 hairpin that participates in binding to VPS26 and OTULIN (Fig. 4A). Because these partners form mutually exclusive and functionally opposing complexes with SNX27, we tested whether mutations of Ser-62 could influence these protein-protein interactions by performing GST pulldown assays using lysates of HEK293T cells co-expressing myc-OTULIN and GST-SNX27 variants. The phospho-mimetic S62D mutant significantly reduced OTULIN binding compared to wild-type SNX27 (Fig. 4B and C). In contrast, the S62A mutant retained OTULIN binding comparable to the wild type (Fig. 4B and C). Mutations of the previously characterized Ser-51 phosphorylation site did not alter SNX27-OTULIN association (Fig. 4B and C), consistent with the position of Ser-51 outside the OTULIN-binding interface (Fig. 4A). To further confirm this regulation, we directly measured the binding affinity between purified OTULIN and the isolated SNX27 PDZ domain by isothermal titration calorimetry. Wild-type SNX27 PDZ bound OTULIN with a dissociation constant (K_d_) of 87 nM, whereas the S62D phospho-mimetic mutant showed weaker binding (K_d_ = 146 nM, Fig. 4D and SI Appendix, Table S1). On the other hand, S62A, S51A, and S51D phosphomutants bound OTULIN with similar affinity relative to the wild-type SNX27 PDZ domain (Fig. 4D and SI Appendix, Table S1). Using the same GST pulldown assay, we also tested the effects of Ser-62 mutations on VPS26 binding. Unlike OTULIN binding, the phospho-deficient S62A mutant produced an opposite effect. It significantly reduced VPS26 binding compared with wild-type SNX27, whereas the S62D phospho-mimetic mutant maintained VPS26 binding at levels comparable to the wild-type (Fig. 4E and F). Our results therefore confirmed the functional importance of Ser-62 phosphorylation in maintaining the balance of SNX27 interactions with OTULIN and VPS26, further supporting its role in regulating SNX27 complex assembly.

**Figure 4.**
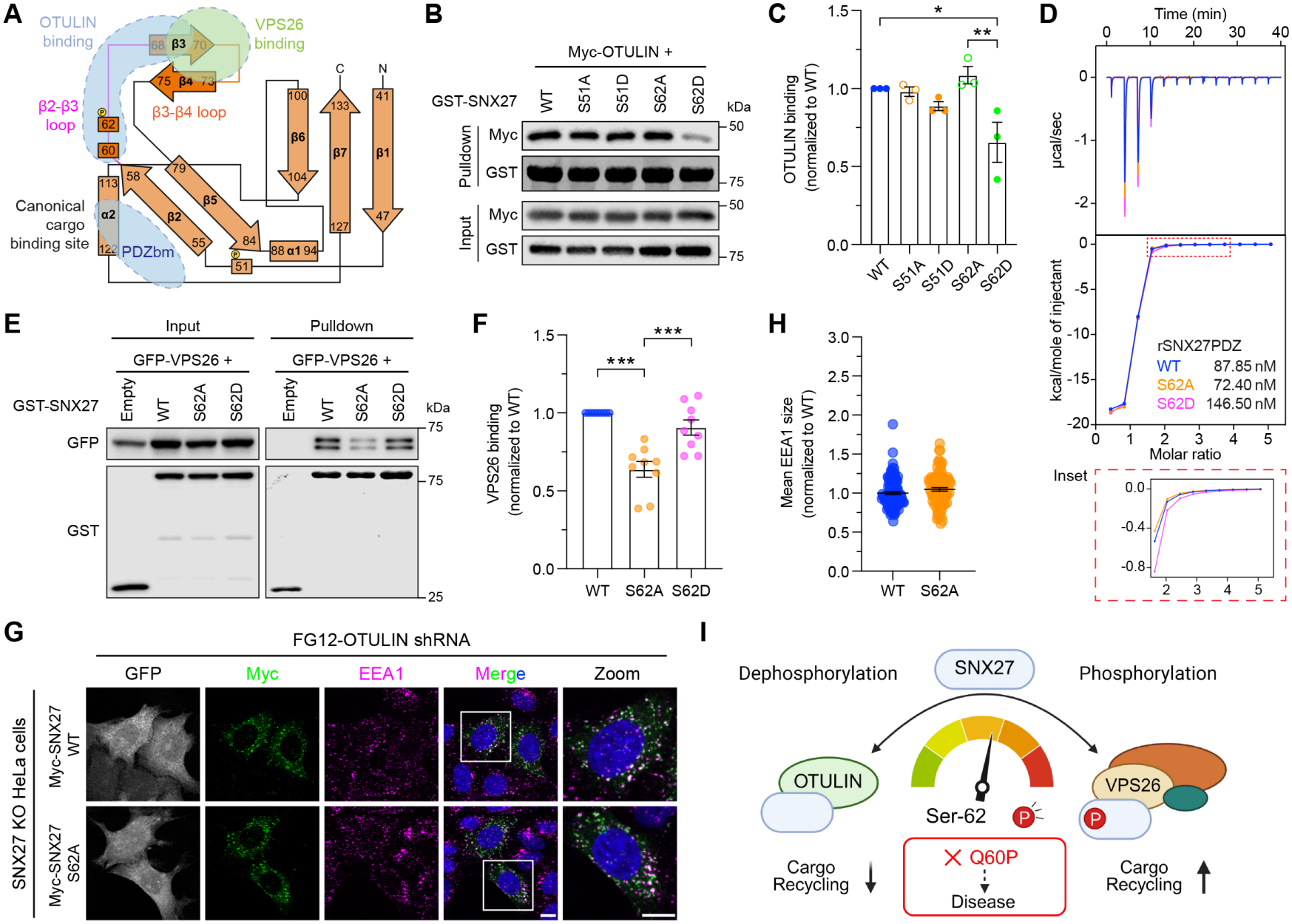
Ser-62 phosphorylation regulates SNX27 binding to OTULIN and VPS26. (A) Topology diagram of SNX27 showing the canonical PDZbm binding site and the VPS26A and OTULIN binding sites on the β3-β4 hairpin and highlighting the location of Ser-62. (B) Western blot analyses of cell lysates (input) or GST pulldown fractions of HEK293T cells expressing GST-SNX27 (wild-type or phosphomutants) and myc-OTULIN with myc and GST antibodies. GST-SNX27 in the pulldown fraction is shown as bands on a Coomassie blue-stained gel. (C) Quantification of OTULIN binding to each SNX27 phosphomutant. Data represent the mean ± SEM of band intensities normalized to SNX27 WT values (n = 3; from three independent experiments). ∗p < 0.05, ∗∗p < 0.01 using one-way ANOVA with Tukey’s multiple comparison test. (D) ITC experiments comparing the binding of rat SNX27-PDZ, either wild-type (blue), S62A (orange), or S62D (magenta), to the purified human OTULIN protein. (E) Western blot analyses of cell lysates (input) or GST pulldown fractions of HEK293T cells expressing GST-SNX27 (either WT, S62A, or S62D) and GFP-VPS26 with GFP and GST antibodies. GST-SNX27 in the pulldown fraction is shown as bands on a Coomassie blue-stained gel. (F) Quantification of VPS26 binding to each SNX27 phosphomutant. Data represent mean ± SEM of band intensities normalized to SNX27-WT values (n = 9; from nine independent experiments). ∗∗∗p < 0.001 using one-way ANOVA with Tukey’s multiple comparison test. (G) Representative confocal images of SNX27 KO HeLa cells co-expressing FG12-OTULIN shRNA (pseudocolored in gray) and myc-SNX27 (WT, S62A, or S62D, green), immunostained for the early endosome marker EEA1 (magenta). DAPI-stained nuclei are shown in blue. Scale bar, 10 μm. (H) Quantification of EEA1-positive puncta average size normalized to the value of cells expressing Myc-SNX27 WT. Data are presented as mean ± SEM (WT, n = 105 cells and S62A, n = 89; from three independent cultures). No significant statistical difference was detected using a Mann-Whitney test. (I) Proposed model illustrating how Ser-62 phosphorylation within the β2-β3 loop of the SNX27 PDZ domain tunes the balance between OTULIN association and VPS26 engagement, thereby regulating cargo recycling. The neighbouring disease-associated variant Q60P perturbs this regulatory region, disrupting partner binding and impairing receptor recycling.

Based on these data, we posited that the apparent enlargement of early endosomes in HeLa cells expressing the SNX27 S62A phospho-deficient mutant might be caused by the augmentation of SNX27-OTULIN interaction. To test this hypothesis, we knocked down OTULIN using previously characterized shRNAs (49) (SI Appendix, Fig. S3A and B) and analyzed the size of EEA1-positive endosomes in SNX27 KO HeLa cells expressing myc-SNX27 (either wild-type or S62A). Depletion of OTULIN restored the size of early endosomes in cells expressing the myc-SNX27 S62A mutant (Fig. 4G and H), confirming that enhanced OTULIN interaction negatively regulates SNX27 function and endosome dynamics. These data suggest that normal endosomal organization and dynamics require balanced regulation of SNX27 binding to OTULIN and VPS26. Overall, these results support a model in which Ser-62 phosphorylation regulates SNX27 complex assembly by modulating its interactions with OTULIN and VPS26, providing a mechanistic basis for its role in SNX27-dependent cargo sorting and recycling (Fig. 4I).

### An epilepsy-associated *SNX27* variant disrupts SNX27 phosphorylation and binding to OTULIN/VPS26

Having identified Ser-62 as an important regulatory phosphorylation site that modulates SNX27 partner association and cargo recycling, we examined the functional consequences of a *SNX27* genetic variant (Q60P; ClinVar accession: RCV001901846) associated with severe myoclonic epilepsy in infancy (also known as Dravet syndrome). GST pulldown assays revealed that the Q60P variant significantly reduced SNX27 binding to both OTULIN (Fig. 5A and B) and VPS26 (Fig. 5C and D). Although Gln-60 forms a direct hydrogen bond with OTULIN within the extended OTULIN-binding interface (29), it is located outside the core VPS26-binding surface. The concurrent reduction in both interactions therefore suggested a broader perturbation of the local regulatory region rather than a selective effect on a single binding partner. We explored this possibility using computational structural analyses. AlphaFold3 modeling predicted that the polar side chain of Gln-60 in the SNX27 PDZ domain extends across the β2-β3 loop and forms a local contact with the backbone of Gly-64, potentially contributing to stabilization of the loop conformation. Replacement of Gln-60 with a proline residue removes the polar side chain and introduces a conformationally constrained pyrrolidine ring at this position, thereby eliminating the predicted Gln-60/Gly-64 contact and altering the local geometry of the β2-β3 loop (SI Appendix, Fig. S4A and B). CABS-flex 3.0 simulations also predicted increased residue fluctuations in the Q60P model, with the most pronounced increase centered on the Ser-62-containing β2-β3 loop (SI Appendix, Fig. S4C) (50). Together, these *in silico* analyses suggest that Q60P perturbs the local structural organization and dynamics of the β2-β3 loop. Moreover, the Q60P mutation also resulted in a significant reduction in SNX27 phosphorylation at Ser-62 (Fig. 5E and F).

**Figure 5.**
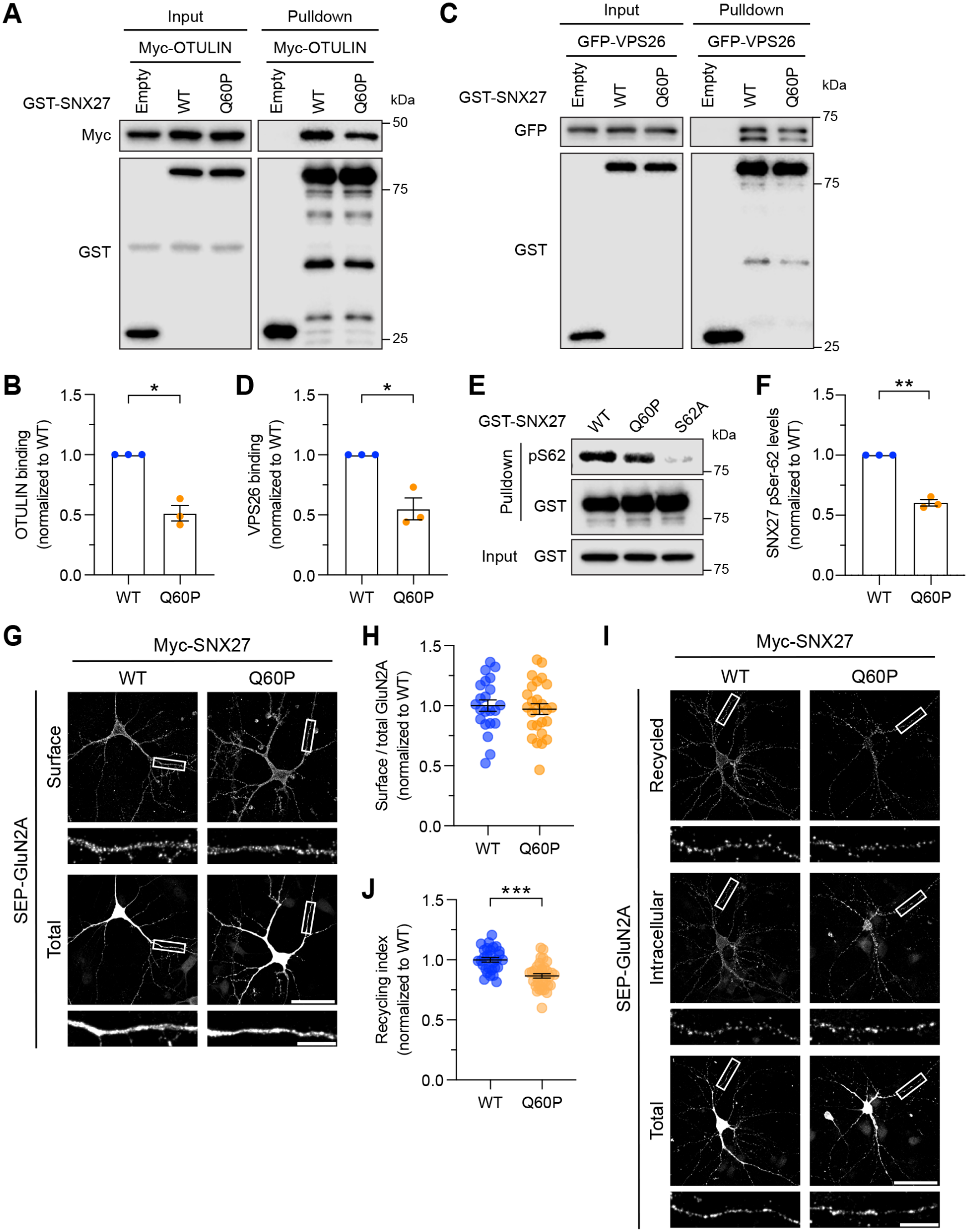
The Q60P disease-associated mutation in the β2-β3 loop disrupts SNX27 functions. (A) Western blot analyses of cell lysates (input) or GST pulldown fractions of HEK293T cells co-expressing myc-OTULIN and GST or GST-SNX27 (wild-type or Q60P) with myc and GST antibodies. (B) Quantification of myc-OTULIN binding to wild-type SNX27 and the Q60P variant. Data represent mean ± SEM of band intensities normalized to SNX27 WT values (n = 3; from three independent experiments). ∗p < 0.05 using a two-tailed paired t-test. (C) Western blot analyses of cell lysates (input) or GST pulldown fractions of HEK293T cells co-expressing GFP-VPS26 and GST or GST-SNX27 (wild-type or Q60P) with GFP and GST antibodies. (D) Quantification of GFP-VPS26 binding to wild-type SNX27 and the Q60P variant. Data represent mean ± SEM of band intensities normalized to SNX27 WT values (n = 3; from three independent experiments). ∗p < 0.05 using a two-tailed paired t-test. (E) Western blot analysis of SNX27 phosphorylation at Ser-62 in lysates of HEK293T cells expressing GST-SNX27 (either wild-type, Q60P, or S62A) following GST pulldown. (F) Quantification of SNX27 Ser-62 phosphorylation levels in wild-type SNX27 and the Q60P mutant. The pS62/GST ratios were normalized to the SNX27 WT values. Data are presented as mean ± SEM (n=3; from three independent cultures). ∗∗p < 0.01 using a two-tailed paired t-test. (G) The SNX27 Q60P mutant does not regulate SEP-GluN2A surface expression under basal conditions. Primary hippocampal neurons were transfected with plasmids encoding myc-SNX27 (either wild-type or Q60P) at DIV13. Representative images of surface and total SEP-GluN2A in a neuron from each group, together with enlarged images of the boxed regions, are shown. Scale bars, 50 μm and 10 μm (enlarged images). (H) Quantification of the surface/total SEP-GluN2A ratio normalized to the value of control neurons expressing myc-SNX27 WT. Data are presented as mean ± SEM (WT, n = 22 neurons; Q60P, n = 26; from three independent cultures). (I) The SNX27 Q60P mutant reduces the constitutive recycling of SEP-GluN2A. Transfected neurons were incubated with rabbit anti-GFP antibodies, and receptors were allowed to internalize for 30 min as above. Non-internalized SEP-GluN2A was blocked with anti-rabbit Fab fragments. Neurons were returned to 37°C for 30 min to allow internalized receptors to recycle to the plasma membrane. (J) Quantification of the SEP-GluN2A recycling index normalized to the value of neurons expressing myc-SNX27 WT. Data are presented as mean ± SEM (WT, n = 29 neurons; Q60P, n = 34; from three independent cultures). ∗∗∗p < 0.001 using Welch’s t-test.

To determine whether the Q60P mutant affected SNX27-dependent receptor trafficking, we measured the levels of surface GluN2A-NMDARs in primary hippocampal neurons. Similar to the S62A phospho-deficient mutant, Q60P did not alter the steady-state expression of surface GluN2A, but it significantly impaired receptor recycling to the neuronal surface (Fig. 5G-J). Collectively, Q60P reduced OTULIN and VPS26 association, decreased phosphorylation at the adjacent Ser-62 residue, and impaired NMDAR recycling. Our study therefore identifies the Gln-60 and Ser-62-containing β2-β3 loop as a regulatory element that contributes to SNX27 partner engagement and receptor recycling.

## Discussion

Efficient endosomal recycling requires the coordinated recognition of internalized cargoes and the assembly of trafficking machinery that directs them back to the plasma membrane. The SNX27-retromer complex is a major machinery that mediates endosomal recycling of hundreds of cargo molecules in cells (5, 6). SNX27 also binds OTULIN with high affinity, which negatively regulates SNX27-retromer complex assembly, cargo binding, and trafficking (29). However, the molecular mechanism that regulates the differential binding of SNX27 to OTULIN and VPS26 remains unclear. Here, we identify phosphorylation of Ser-62 within the β2-β3 loop of the SNX27 PDZ domain as a previously unrecognized regulatory mechanism that controls SNX27 partner engagement and endosomal cargo recycling.

We demonstrate that SNX27 is phosphorylated at Ser-62 *in vitro* and that endogenous Ser-62 phosphorylation increases following neuronal stimulation and contextual fear conditioning, indicating that this modification is responsive to physiologically relevant stimuli. Functionally, preventing phosphorylation at this site impaired GluN2A-containing NMDAR recycling, attenuated activity-dependent receptor delivery to the neuronal surface, and disrupted recycling of the non-neuronal cargoes, including ASCT2 and GLUT1. Mechanistically, Ser-62 phosphorylation altered the association of SNX27 with VPS26 and OTULIN, supporting a model in which phosphorylation regulates the assembly of SNX27-containing trafficking complexes. The importance of this regulatory region is further underscored by the disease-associated Q60P variant, which reduced Ser-62 phosphorylation, disrupted partner interactions, and impaired receptor recycling.

This phosphorylation mechanism expands current models of SNX27 regulation. Previous studies have shown that phosphorylation can influence SNX27-dependent trafficking either by modifying cargo PDZbm or by regulating cargo engagement through phosphorylation of the SNX27 PDZ domain at Ser-51 (7, 10, 11, 30, 31). However, these mechanisms primarily affect cargo recognition and are not known to regulate interactions with non-cargo partners. Our findings identify Ser-62 phosphorylation as a distinct layer of control that modulates SNX27 association with OTULIN and VPS26. Structurally, Ser-62 is located within the β2-β3 loop adjacent to the β3-β4 hairpin that mediates binding to both proteins (4, 29), placing it at a strategic interface that can influence the assembly of functionally distinct SNX27 complexes. Consistent with this model, phospho-deficient and phospho-mimetic mutants exhibited divergent interaction and trafficking profiles. SNX27 S62D displays weaker binding to OTULIN in both ITC and cellular pulldown assays. Conversely, S62A shows reduced VPS26 association despite Ser-62 lying outside the VPS26-binding interface, likely reflecting sequestration of SNX27 by OTULIN. Supporting this interpretation, the expression of the S62A mutant causes enlargement of early endosomes, a phenotype fully rescued by OTULIN depletion. Functionally, S62A impairs recycling of multiple SNX27 cargoes, including GluN2A-containing NMDARs, ASCT2, and GLUT1. Together, these findings support a model in which Ser-62 phosphorylation promotes productive SNX27-retromer assembly while limiting OTULIN association.

The similarity between wild-type SNX27 and S62D suggests that Ser-62 may be substantially phosphorylated under basal conditions, whereas the effects of OTULIN depletion indicate that the consequences of Ser-62 phosphorylation depend not only on the modification itself but also on the local availability of interacting partners. The broader significance of this regulatory mechanism is likely to extend beyond VPS26 and OTULIN. SNX27 operates within a highly interconnected trafficking network that includes retromer, ESCPE-1, WASH, FAM21 and VARP, which together coordinate cargo retrieval, endosomal sorting and recycling carrier formation (45, 46, 51, 52). By modulating interactions within the PDZ domain, Ser-62 phosphorylation may influence how SNX27 engages with the broader machinery. Whether Ser-62 phosphorylation also affects the recruitment or assembly of WASH, ESCPE-1, or VARP remains to be determined.

The observed increase in hippocampal Ser-62 phosphorylation following contextual fear conditioning further links this regulatory mechanism to behaviourally relevant neuronal activity and supports a possible role in learning-associated synaptic plasticity. In neurons, this modification provides a potential mechanism for coupling synaptic activity to mobilization of intracellular receptor pools. Coordinated phosphorylation of both GluN2A (10, 11) and SNX27 could enhance receptor capture and recycling efficiency during periods of heightened activity. This is further supported by the fact that both GluN2A and SNX27 are substrates of CaMKIIα, a major protein kinase that is activated during synaptic potentiation. Proteomic profiling in primary rat cortical neurons also uncovers CaMKIIβ and CaMKIIδ in the SNX27 interactome, which could also serve as the protein kinase for SNX27 (13). It is plausible that SNX27 associates with CaMKII holoenzymes of varying isoform composition in neurons.

Our study also uncovers the functional importance of the β2-β3 loop’s structural flexibility for SNX27 function. A rare *SNX27* genetic variant associated with Dravet syndrome, a missense mutation from Gln-60 to proline (Q60P), increases the rigidity of the β2-β3 loop within the PDZ domain. Consequently, the Q60P mutant reduces not only the level of Ser-62 phosphorylation but also disrupts SNX27 interaction with both VPS26 and OTULIN, thereby impairing the recycling of GluN2A-NMDARs. Although NMDAR gain- or loss-of-function can lead to neuronal hyperexcitability and epileptic seizures (53, 54), SNX27 also regulates the trafficking of other neuronal cargoes that can contribute to this phenotype, including AMPARs (13–15, 24) and neuroligin-2, which controls GABA_A_ receptor clustering (55). We posit that the imbalance between excitatory and inhibitory signaling in SNX27-defective neurons likely underlies the neurological deficits in patients carrying *SNX27* mutations. Future studies focused on restoring SNX27 regulatory mechanisms, complex assembly, and cargo binding will provide therapeutic benefits for SNX27-related neurological disorders.

## Materials and Methods

### Animals

Adult female Sprague-Dawley rats and their embryos (male and female) at embryonic day 18 were used to isolate primary hippocampal and cortical neurons. Adult C57BL/6J mice (22 weeks of age; both males and females) were used for contextual fear conditioning experiments. All research procedures involving the use of animals were conducted in accordance with the Australian Code of Practice for the care and use of animals for scientific purposes and were approved by the University of Queensland Animal Ethics Committee (2021/AE511 and 2023/AE578).

### Antibodies

The following antibodies were obtained commercially: chicken anti-GFP (Cat# GFP-1020, Aves labs), rabbit anti-GFP (Cat# 50430-2-AP, Proteintech), mouse anti-GST (Cat# 66001-2-Ig, Proteintech), rabbit anti-pan CaMKII (Cat# 4436, Cell Signaling Technology), mouse anti-β-actin (Cat# sc-47778, Santa Cruz Biotechnology), mouse anti-myc (Cat# sc-40, Santa Cruz Biotechnology), rabbit anti-myc (Cat# 16286-1-AP, Proteintech), rabbit anti-ASCT2 (Cat# 8057, Cell Signaling Technology), mouse anti-LAMP1 (Cat# 555798, BD Biosciences), mouse anti-EEA1 (Cat# 610456, BD Biosciences), rabbit anti-GLUT1 (Cat# ab15309, Abcam) and rabbit anti-OTULIN (Cat# 14127, Cell Signaling Technology). The rabbit anti-SNX27 antibody (10) was a gift from Dr. Katherine Roche (National Institutes of Health). The rabbit polyclonal antibodies against SNX27 phospho-Ser-62 were generated by ABclonal using the KLH-conjugated phosphopeptide, C-RGQV(pS)EGGQ. The crude serum was first pre-absorbed with the non-phosphorylated peptide and subsequently affinity-purified with the phosphorylated peptide. Alexa-conjugated secondary antibodies were purchased from Thermo Scientific. HRP-conjugated secondary antibodies were obtained from GE Healthcare and Santa Cruz Biotechnology.

### DNA constructs

Various plasmids that encode wild-type SNX27 cDNA (pCIS-SNX27, pRK5-myc-SNX27, FUW-myc-SNX27) or shRNA (FG12-SNX27-shRNA), pRK5-SEP-GluN2A, pEGFP-CamKIIα, pEGFP-tCaMKIIα and pEGFP-VPS26 have been described previously (7, 11). SNX27 S62A phospho-deficient mutant was generated by an overlapping PCR protocol with the following primers: 5’-CCA AGT GGC CGA GGG CGG GCA ACT G-3’ and 5’-CCC TCG GCC ACT TGG CCC CGC AC-3’. SNX27 S62D phospho-mimetic mutant was generated by an overlapping PCR protocol with the following primers: 5’-CCA AGT GGA CGA GGG CGG GCA ACT G-3’ and 5’-CCC TCG TCC ACT TGG CCC CGC AC-3’. SNX27 Q60P disease-associated variant was generated by an overlapping PCR protocol with the following primers: 5’-CGG GGC CCA GTG AGC GAG GGC G-3’ and 5’-CTC GCT CAC TGG GCC CCG CAC GTT GAA G-3’. Plasmids encoding GFP-tagged SNX27 (WT, S62A or S62D) were constructed by subcloning the corresponding cDNAs into the pEGFP-C3 vector. pRK5-myc-OTULIN was subcloned from pOPINB-OTULIN (Addgene plasmid # 61464, a gift from David Komander) (49). Four OTULIN-targeting shRNA constructs were generated by cloning oligonucleotides into the FG12 vector, using targeting sequences previously reported for siRNA-mediated knockdown (49). The targeting sequences were 5′-GACTGAAATTTGATGGGAA-3′ (shRNA#1), 5′-CAAATGAGGCGGAGGAATA-3′ (shRNA#2), 5′-ACAGATAGCTTGTGATGAA-3′ (shRNA#3), and 5′-GCATCAGAACCGAGATTAAG-3′ (shRNA#4).

### Mammalian cell culture and transfection

HEK293T (ATCC CRL-3216), HeLa control, and SNX27 KO (7) cells were maintained in Dulbecco’s modified Eagle’s medium (DMEM; Gibco) containing 4.5 g/L glucose and supplemented with 10% fetal bovine serum (FBS), 50 U/mL penicillin, and 50 μg/mL streptomycin at 37°C in a humidified atmosphere of 5% CO_2_. HEK293T cells were seeded into 6-cm culture dishes one day before transfection and transiently transfected using the calcium phosphate precipitation method. For each condition, 2.5 μg of plasmid DNA (or 1 μg for empty vector controls) was mixed with 2X BBS buffer and 125 mM CaCl_2_. Cells were harvested and lysed 24 h after transfection for subsequent assays. SNX27 KO HeLa cells were transiently transfected using Lipofectamine 2000 (Invitrogen) according to the manufacturer’s instructions. Cells were fixed 48 h after transfection and processed for immunofluorescence staining.

### Primary neuronal cultures

Primary rat hippocampal and cortical neurons were prepared from Sprague-Dawley rat embryos at embryonic day 18 as previously described (37, 56). In brief, cortical and hippocampal tissues were digested in 30 U papain (Worthington) solution for 20 min at 37°C, then triturated with fire-polished Pasteur pipettes to obtain a single-cell suspension. Neurons were plated on poly-L-lysine-coated 12-well plates at densities of 80,000 (hippocampal) or 200,000 (cortical) cells per well. Cultured neurons were maintained in Neurobasal medium supplemented with 2% B-27 (Invitrogen), 2 mM GlutaMAX (Invitrogen), and 1% penicillin/streptomycin (Invitrogen) in a 37°C incubator with 5% CO_2_. Neurons were fed twice weekly with Neurobasal medium supplemented with 0% FBS (hippocampal) or 1% FBS (cortical). To inhibit glial proliferation in cortical cultures, 5 μM uridine and 5 μM 5’-fluoro-2’-deoxyuridine (Sigma) were added to cortical cultures at day *in vitro* (DIV) 5. Hippocampal neurons were transfected at DIV 12-13 using Lipofectamine 2000 (Invitrogen) per the manufacturer’s instructions and processed at DIV 15-16.

### GST pulldown assay and λ-phosphatase treatment

Transfected HEK293T cells were lysed with ice-cold cell lysis buffer (1% Triton X-100, 1 mM EDTA, 1 mM EGTA, 50 mM NaF, 5 mM Na-pyrophosphate in PBS) supplemented with EDTA-free protease inhibitor cocktail (Sigma-Aldrich). For experiments assessing phosphorylation levels, phosphatase inhibitor cocktail (AG Scientific) was additionally added. Cell lysates were incubated with rotation for 30 min at 4°C, followed by centrifugation at 20,627 *g* for 20 min at 4°C to remove cell debris. The cleared supernatants were then incubated with glutathione agarose beads (Thermo Scientific) pre-equilibrated in ice-cold lysis buffer. Following three washes with ice-cold lysis buffer, protein-bound beads were either eluted directly or treated with λ-protein phosphatase. For phosphatase treatment, beads were incubated with 1 μL of enzyme (New England Biolabs) in a 50 μL reaction containing 5 μL of 10X NEBuffer for Protein MetalloPhosphatases and 5 μL of 10 mM MnCl_2_ at 30°C for 30 min. Bound proteins were subsequently eluted in 2X SDS sample buffer by heating at 95°C for 10 min. Samples were stored at −30°C until analysis by immunoblotting.

### Recombinant protein expression and purification

Recombinant full-length human SNX27 (hSNX27), rat SNX27 PDZ domain (rSNX27-PDZ), and full-length human OTULIN (hOTULIN) were expressed in *Escherichia coli* BL21 (DE3) cells using the protocol as previously described (51). In brief, protein expression was induced with 0.8 mM IPTG at 20°C for 16-18 h. Bacterial pellets were resuspended in lysis buffer containing 20 mM Tris-HCl (pH 8.0), 500 mM NaCl, 5% glycerol, 1 mM β-mercaptoethanol, 1% Triton X-100, 1 mM benzamidine, and 10 μg/mL DNase I, followed by high-pressure homogenization at 35 kPsi. Cell lysates were clarified by centrifugation at 43,550 *g* for 30 min at 4°C, and recombinant proteins were purified by affinity chromatography. His-hSNX27 and hOTULIN were purified using Ni-NTA and TALON metal affinity resins, respectively, whereas GST-tagged rSNX27-PDZ was purified using glutathione Sepharose resin. Bound proteins were eluted using imidazole or reduced glutathione, as appropriate, and further purified by size-exclusion chromatography using Superdex 200 (hSNX27) or Superdex 75 (rSNX27-PDZ and hOTULIN) columns. Protein purity was assessed by SDS-PAGE and Coomassie Brilliant Blue staining.

### *In vitro* kinase assay

*In vitro* kinase assays were performed using purified, full-length recombinant hSNX27 and CaMKIIα (Sigma-Aldrich, Cat# C9869). Reactions containing 7.5 μg of hSNX27, increasing amounts of CaMKIIα (0, 10, 25, 50, 100, or 200 ng), 5 mM CaCl_2_, 0.75 μg of calmodulin, and 250 μM ATP were prepared in kinase assay buffer (20 mM Tris-HCl, 10 mM MgCl_2_, 0.1 mM EDTA, and 0.25 mM DTT, pH 7.5) and incubated at 30°C for 25 min. Following incubation, reaction aliquots were snap-frozen in liquid nitrogen for subsequent mass spectrometry analysis. The remaining samples were mixed with 3X SDS sample buffer and heated at 95°C for 10 min. SNX27 phosphorylation was assessed by Mn^2+^-Phos-tag SDS-PAGE and immunoblotting.

### SDS-PAGE, Phos-tag SDS-PAGE and Western blotting

Protein samples were separated on 7.5%, 10%, or 12% SDS-PAGE gels at 110 V for 1-2 h. For analysis of protein phosphorylation, Mn^2+^-Phos-tag SDS-PAGE was performed using 6% resolving gels containing 50 μM Phos-tag acrylamide (FUJIFILM Wako Pure Chemical Corporation) and 4% stacking gels. Proteins were separated at a constant current of 25 mA for approximately 150 min. Before transfer, Phos-tag gels were washed twice in transfer buffer containing 1 mM EDTA for 10 min, followed by two additional 10-min washes in transfer buffer without EDTA. Proteins were transferred onto PVDF membranes at 100 V for 2 h for conventional SDS-PAGE or at 30 V for 16 h at 4°C for Phos-tag SDS-PAGE. Membranes were blocked in 5% skim milk in TBS-T for 1 h, then washed 3 times with TBS-T before overnight incubation with primary antibodies at 4°C. Membranes were subsequently washed five times with 1% skim milk in TBS-T and incubated with HRP-conjugated secondary antibodies (1:10,000) for 1 h at room temperature. Following extensive washes, immunoreactive bands were visualized using the enhanced chemiluminescence (ECL) method. Images were acquired using an Odyssey Fc imaging system (LI-COR) and quantified using Image Studio software.

### Mass spectrometry analysis

Samples from *in vitro* kinase assays containing recombinant SNX27 in the presence or absence of CaMKIIα (200 ng) were digested with trypsin and enriched for phosphopeptides using titanium dioxide as described previously (57). The samples were analyzed by LC-MS/MS using an Ultimate 3000 RSLC nano system and a Q Exactive Plus hybrid quadrupole-orbitrap mass spectrometer (Thermo Fisher Scientific) on a 300 × 0.075 mm column packed with ReproSil Pur C18 AQ 1.9 µm resin (Dr Maisch). The samples were loaded in 99% reversed-phase buffer A (0.1% formic acid) and 1% buffer B (0.1% formic acid, 90% acetonitrile). The gradient, at 250 nL/min, was from 1% buffer B to 5% buffer B in 1 min, to 25% buffer B in 34 min, to 35% buffer B in 2 min, to 99% buffer B in 1 min, and held at 99% buffer B for 2 min. The MS settings were the same as described previously (57), except that the MS/MS scans were at a resolution of 17,500; the top 14 peptide signals were selected for MS/MS with a maximum scan time of 100 ms, and dynamic exclusion was set to 40 s. Peptide identification was performed using MaxQuant 1.6.7.0 against the UniProtKB *Homo sapiens* reference proteome, downloaded on May 27, 2022, and confirmed by manual inspection. Relative phosphopeptide abundance was assessed by manual integration of extracted ion chromatograms within FreeStyle 1.5.93.34, with peak areas compared between control and CaMKIIα-treated samples.

### Isothermal titration calorimetry (ITC)

ITC experiments were performed at 25°C using a MicroCal PEAQ-ITC instrument (Malvern Panalytical) in 20 mM Tris-HCl, pH 8.0, 200 mM NaCl, and 5% glycerol. To assess the interaction between OTULIN and SNX27, 500 μM full-length human OTULIN was titrated into 20 μM rat SNX27 PDZ domain (either wild-type or mutants). Titrations consisted of an initial injection of 0.4 μL followed by 12 injections of 3.2 μL at 180-s intervals, with a stirring speed of 850 rpm. Binding heats were obtained by integrating the injection peaks and correcting for dilution heats. Data were analyzed using the MicroCal PEAQ-ITC analysis software and fitted to a single-site binding model to determine the dissociation constant (K_d_), binding enthalpy (ΔH), Gibbs free energy (ΔG), and entropic contribution (-TΔS). The binding stoichiometry (N) was initially fitted and subsequently fixed at 1 when the fitted value was close to unity. All experiments were performed at least twice to assess reproducibility.

### Glycine-induced chemical LTP (cLTP)

Mature primary neurons at DIV 15-16 were washed and incubated in pre-warmed artificial cerebrospinal fluid with low Mg^2+^ (ACSF; containing 0.4 mM MgCl_2_, 2 mM CaCl_2_, 120 mM NaCl, 5 mM KCl, 30 mM glucose, 25mM HEPES, pH 7.4) supplemented with 20 µM bicuculline (Abcam), 5 µM strychnine (Sigma) and 0.5 µM tetrodotoxin (Abcam) for 1 h at 37°C. cLTP was induced by incubating neurons in pre-warmed low Mg^2+^ ACSF containing 200 µM glycine, 20 µM bicuculline and 5 µM strychnine for 5 min at room temperature. Following stimulation, neurons were either collected immediately or allowed to recover for an additional 5 or 10 min in glycine-free low-Mg^2+^ ACSF.

### Contextual fear conditioning and hippocampal protein extraction

Mice were habituated to the conditioning chamber for 2 min before undergoing four consecutive training trials, each consisting of a 30-s auditory tone (80 dB) co-terminating with a 2-s foot shock (0.7 mA), separated by 2-min inter-trial intervals. Control mice remained undisturbed in their home cages and were not exposed to the conditioning procedure. Mice were euthanized at 30 min following fear conditioning or once collected from the home cage (for the control group). Hippocampal tissues were rapidly dissected and snap-frozen. Tissues were then homogenized using a Dounce homogenizer in ice-cold Cytoplasmic Extraction Buffer (CEB) from the Subcellular Protein Fractionation Kit for Tissues (Cat. No. 87790, Thermo Fisher Scientific) supplemented with EDTA-free protease inhibitor cocktail (Roche). The resulting tissue homogenates were prepared in SDS-containing sample buffer and heated at 50 °C for 20 min before immunoblotting.

### Surface staining and antibody-feeding assays

Surface expression and recycling of SEP-GluN2A in primary hippocampal neurons were assessed using antibody-feeding assays as previously described (11). Briefly, for surface staining, live neurons expressing SEP-GluN2A were incubated with rabbit anti-GFP antibody (1:250) at 4°C for 30 min, then fixed in PBS containing 4% paraformaldehyde and 4% sucrose for 10 min. Neurons were permeabilized with 0.25% Triton X-100 in PBS for 10 min, blocked with 10% normal goat serum for 1 h, and incubated with chicken anti-GFP antibody (1:5000) overnight at 4°C. Surface and total SEP-GluN2A were visualized using Alexa Fluor 568-conjugated anti-rabbit and Alexa Fluor 488-conjugated anti-chicken secondary antibodies, respectively. For recycling assays, live neurons were incubated with rabbit anti-GFP antibody for 20 min at room temperature, then incubated at 37°C for 30 min to allow receptor internalization. Residual surface-bound antibodies were blocked with unconjugated donkey anti-rabbit Fab fragments (1:50) for 20 min at room temperature. Neurons were then returned to 37°C for 30 min to allow internalized receptors to recycle to the plasma membrane. Following fixation, recycled SEP-GluN2A was labeled with Alexa Fluor 647-conjugated anti-rabbit secondary antibody. Neurons were subsequently permeabilized and incubated with chicken anti-GFP antibody, followed by Alexa Fluor 488-conjugated anti-chicken and Alexa Fluor 568-conjugated anti-rabbit secondary antibodies to visualize total and intracellular SEP-GluN2A, respectively. Fluorescence intensities were quantified using ImageJ (NIH), and data were expressed as the surface-to-total GluN2A ratio or recycling index [recycled/(surface + internalized) GluN2A].

### Lentivirus packaging and transduction

Lentiviral particles were produced in HEK293T cells by transfecting them with 7 μg of the target plasmid, 3 μg each of pMD2.G (Addgene #12259), pRSV-Rev (Addgene #12253), and pMDLg/pRRE (Addgene #12251) plasmids using the calcium-phosphate precipitation method. The supernatant containing lentivirus was collected 48 h post-transfection, filtered through a 0.45 μm cellulose acetate membrane, and concentrated either by ultracentrifugation at 106,559 *g* for 2 h at 4°C in a Beckman SW 32 Ti rotor or using PEG-it Virus Precipitation Solution (System Biosciences) per the manufacturer’s instructions. The viral pellet was resuspended in Opti-MEM medium (GIBCO), snap-frozen in liquid nitrogen, and stored at −80°C. HeLa SNX27 KO cells were transduced with lentiviral particles for 6 h, then incubated for an additional 2 days before a surface biotinylation assay. For neuronal SNX27 knockdown, primary cortical neurons were transduced with lentiviral particles expressing SNX27-targeting shRNA for 6 h at DIV 9 and harvested at DIV 15 for immunoblotting.

### Surface biotinylation assay

Cell surface levels of endogenous ASCT2 were assessed by surface biotinylation in HeLa SNX27 KO cells transduced with lentiviruses expressing myc-SNX27 WT, S62A, or S62D. At 48 h post-transduction, live cells were washed with ice-cold ACSF (pH 8.2) and incubated with 0.5 mg/mL sulfo-NHS-SS-biotin (CovaChem) in ACSF (pH 8.2) for 30 min at 4°C. Free biotin was quenched by washing cells three times with ice-cold TBS. Cells were lysed in RIPA buffer (50 mM Tris-HCl, 1% Triton X-100, 0.5% sodium deoxycholate, 0.1% SDS, 2 mM EDTA, 2 mM EGTA, 50 mM NaF, 10 mM sodium pyrophosphate, 150 mM NaCl, pH 7.4) supplemented with EDTA-free protease inhibitor cocktail (Roche) for 30 min at 4°C. Lysates were clarified by centrifugation at 20,627 *g* for 20 min at 4°C. An aliquot of each lysate was collected to determine total ASCT2 levels, while the remaining lysate was incubated with NeutrAvidin beads (Thermo Fisher Scientific) overnight at 4°C to isolate biotinylated surface proteins. Beads were washed three times with ice-cold RIPA buffer, and bound proteins were eluted in 2X SDS sample buffer by heating at 50°C for 30 min. Surface and total ASCT2 levels were determined by immunoblotting. The surface-to-total ASCT2 ratio and total ASCT2 levels normalized to β-actin were expressed relative to the SNX27 KO control group.

### Immunofluorescence staining

HeLa SNX27 KO cells expressing GFP- or myc-SNX27 constructs were fixed with 4% paraformaldehyde and 4% sucrose in PBS for 10 min, permeabilized with 0.25% Triton X-100 in PBS for 10 min, and blocked with 10% normal goat serum in PBS for 1 h. Cells were incubated with primary antibodies overnight at 4°C, followed by Alexa Fluor-conjugated secondary antibodies for 1 h. Confocal images were acquired using a Zeiss LSM710 confocal laser-scanning microscope equipped with a Plan-Apochromat 63×/1.4 NA oil-immersion objective. Colocalization of endogenous ASCT2 or GLUT1 with the lysosomal marker LAMP1 was quantified using Pearson’s correlation coefficient calculated with the Just Another Colocalization Plugin (JACoP) in ImageJ (NIH) (58). For EEA1-positive endosome size analysis, images were subjected to automatic thresholding followed by watershed segmentation to separate adjacent puncta. The average size of EEA1-positive puncta was measured using the Analyze Particles function in ImageJ. The average size was calculated for each cell and normalized to the SNX27 wild-type group.

### Structural modeling and flexibility analysis

Structural models of the wild-type and Q60P mutant SNX27 PDZ domains were generated using AlphaFold 3 (59). The predicted structures were examined to assess local interactions within the Ser-62-containing β2-β3 loop. To evaluate the effect of the Q60P mutation on local structural flexibility, the AlphaFold 3-predicted models were subjected to simulations using CABS-flex 3.0 (50). Residue-wise root-mean-square fluctuation (RMSF) values obtained from the simulations were used to compare the predicted conformational flexibility of the wild-type and Q60P PDZ domains. Structural models were visualized and coloured according to their corresponding RMSF values using UCSF ChimeraX (60).

### Statistical analysis

Statistical analyses were performed using GraphPad Prism 11.0. Comparisons between two groups were performed using two-tailed paired t-tests or Welch’s t-tests, as appropriate. Comparisons among multiple groups were performed using one-way analysis of variance (ANOVA) followed by Tukey’s or Dunnett’s multiple-comparisons tests, as indicated in the figure legends. Data are presented as mean ± standard error of the mean (SEM), unless otherwise stated. Sample sizes (n) represent individual cells, animals, or independent experimental replicates, as specified in the corresponding figure legends. Statistical significance was defined as *p* < 0.05.

## Acknowledgments

We thank the teams at the Queensland Brain Institute (QBI) advanced microscopy and animal behavioural facilities for their support. This work was supported by Australian Research Council (ARC) Discovery Project Grants DP190101390 (to V.A. and B.M.C.) and DP220101645 (to V.A.), Clem Jones Centre for Ageing Dementia Research Flagship Project Grant (to V.A. and J.W.), Donald & Joan Wilson Foundation Project Grant (to J.W.), and a generous donation from Mrs Kay Bryan OAM (to V.A.). V.A. was supported by an ARC Future Fellowship (FT220100485). B.M.C. holds a National Health & Medical Research Council (NHMRC) Investigator Grant. L.Z. and C.L. were supported by University of Queensland Research Training Scholarships. X.L.H.Y. was supported by a Research Training Program Scholarship from the Australian Government and the University of Queensland, as well as the Ian Lindenmayer PhD Top-up Scholarship. Imaging was performed at the QBI Advanced Microscopy Facility, supported by the Australian Government through ARC LIEF grant LE130100078.

## Author Contributions

Conceptualization: L.Z., B.M.C. and V.A. Methodology: L.Z., Q.G., C.L., X.L.H.Y., J.Z.A.T., M.E.G., J.W., B.M.C. and V.A. Investigation: L.Z., Q.G., C.L., X.L.H.Y., J.Z.A.T. and M.E.G. Visualization: L.Z. and V.A. Resources: Z.Y. and R.D.T. Funding acquisition: J.W., B.M.C. and V.A. Project administration: V.A. Supervision: J.W., B.M.C. and V.A. Writing – original draft: L.Z. and V.A. All authors reviewed and edited the manuscript.

## Competing Interest Statement

The authors declare no conflict of interest.

## Supplementary Figures

**Supplementary Figure 1.**
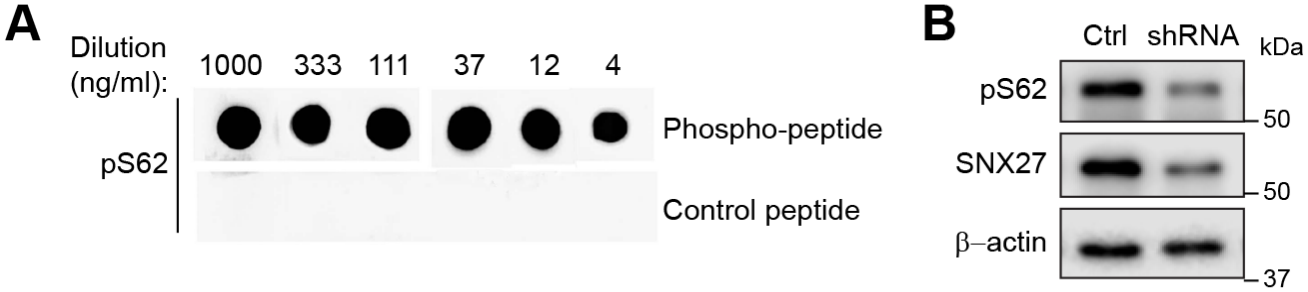
Additional validation of a phospho-specific antibody targeting SNX27 Ser-62. (A) Dot blot analysis of pS62 antibodies raised against the SNX27 phospho-Ser-62 epitope. The phospho- or control antigen peptide was spotted onto nitrocellulose membranes and probed with affinity-purified antibodies at serial dilutions. (B) Primary rat cortical neurons were transduced with lentiviral particles expressing GFP (Ctrl) or SNX27 shRNA. These neurons were lysed and subjected to western blot analyses using antibodies against pS62, SNX27, and β-actin.

**Supplementary Figure 2.**
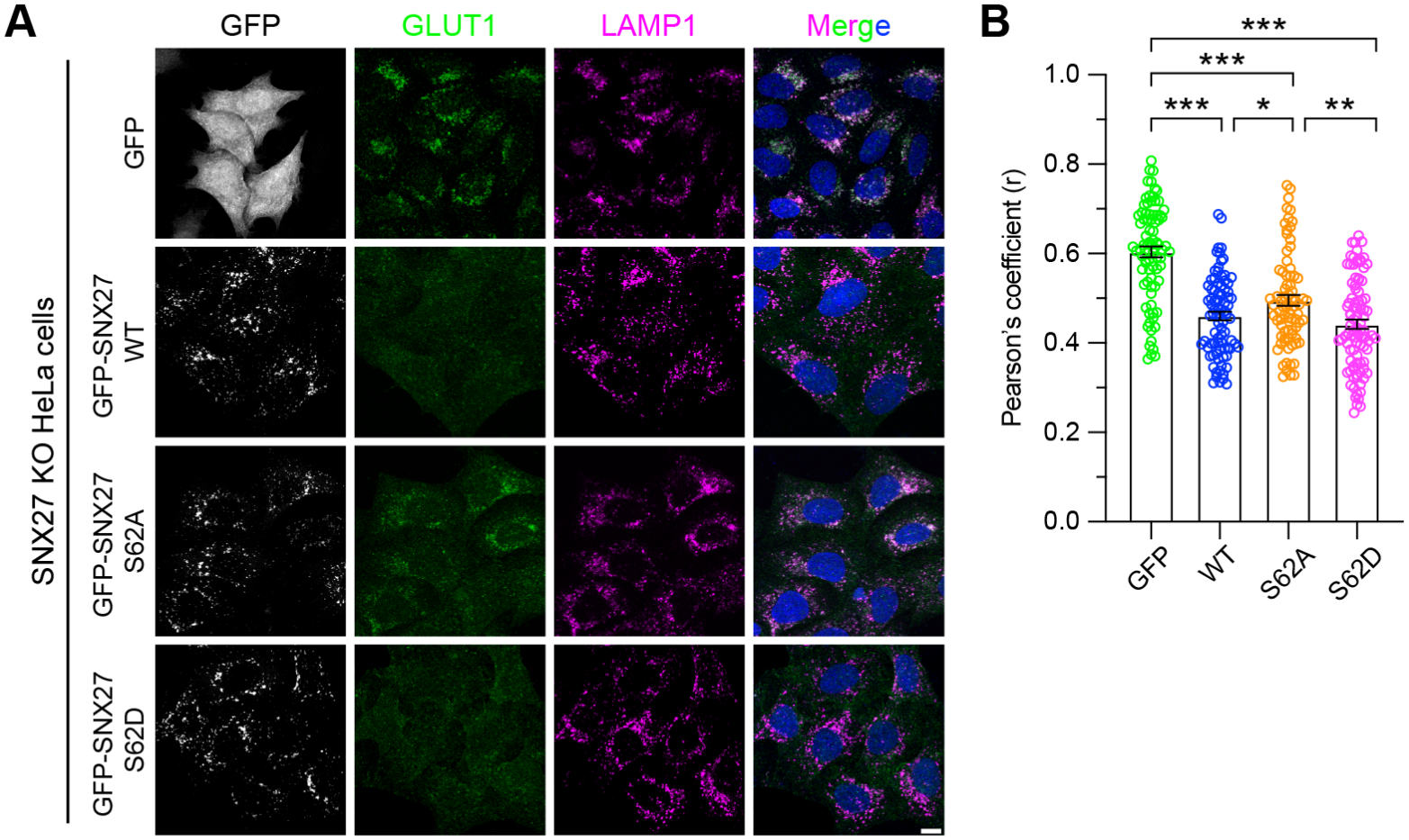
SNX27 Ser-62 phosphorylation regulates endosomal sorting of GLUT1. (A) Representative confocal images of SNX27 KO HeLa cells re-expressing GFP (control) or GFP-SNX27 (either WT, S62A, or S62D), immunostained for GFP (gray), endogenous GLUT1 (green), and the late endosome marker LAMP1 (magenta). DAPI-stained nuclei are shown in blue. Scale bars,10 μm. (B) Quantification of GLUT1-LAMP1 colocalization using Pearson’s correlation coefficient (r) in each of the cells. Data are presented as mean ± SEM (GFP, n = 82 cells; WT, n = 85; S60A, n = 78; S60D, n = 93; from three independent cultures). ∗p < 0.05, ∗∗p < 0.01, ∗∗∗p < 0.001 using one-way ANOVA with Tukey’s multiple comparisons test.

**Supplementary Figure 3.**
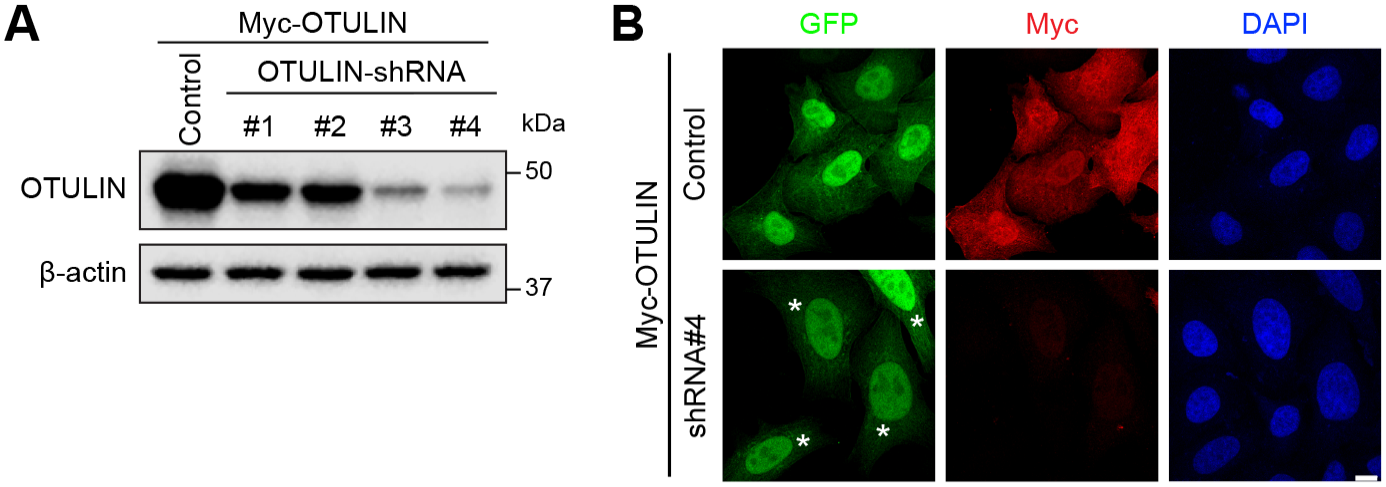
Validation of OTULIN shRNA knockdown efficiency. (A) HEK293T cells were co-transfected with myc-OTULIN and FG12 empty vector (control) or FG12 constructs expressing one of four previously reported OTULIN-targeting shRNAs. OTULIN knockdown efficiency was assessed by immunoblotting for myc-OTULIN. β-actin serves as a loading control. shRNA #4 produced the strongest reduction in myc-OTULIN expression. (B) OTULIN knockdown by shRNA #4 was further assessed by immunofluorescence in HeLa cells co-expressing myc-OTULIN (red) and the indicated FG12 constructs (green). DAPI-stained nuclei are shown in blue. Asterisks indicate transfected cells with reduced myc-OTULIN expression. Scale bar, 10 μm.

**Supplementary Figure 4.**
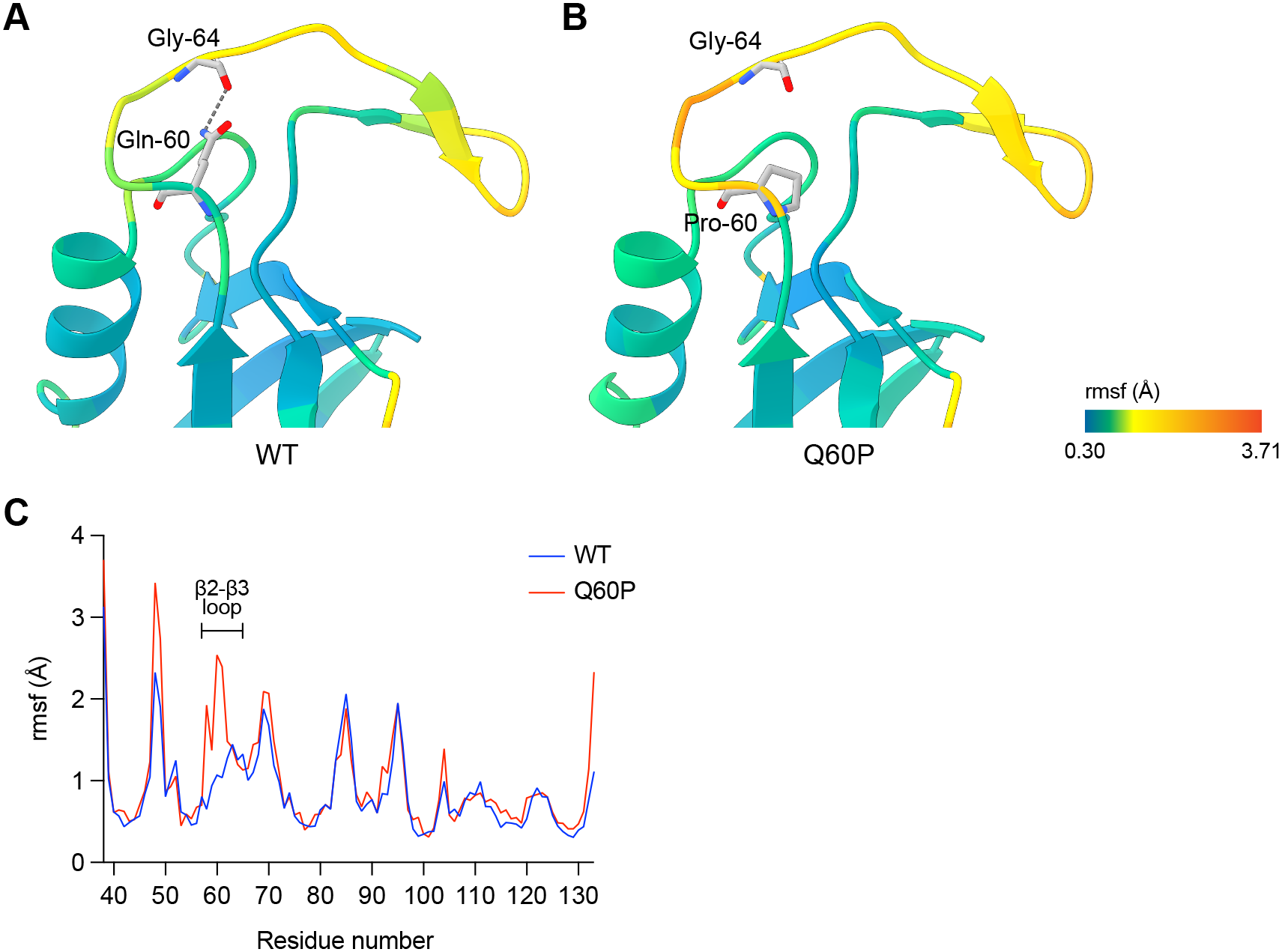
Q60P is predicted to perturb the local structure and flexibility of the β2-β3 loop within the PDZ domain of SNX27. (A-B) AlphaFold3-predicted structures of the SNX27 PDZ domain containing Gln-60 (A) or the Q60P substitution (B). In the wild-type (WT) model, the side chain of Gln-60 forms a polar contact with Gly-64 within the β2-β3 loop (left panel). Substitution of Gln-60 with proline removes the glutamine side-chain amide. It introduces a conformationally constrained residue at this position, resulting in loss of the predicted Gln-60-Gly-64 contact in the Q60P model (right panel). Structures are colored according to residue root-mean-square fluctuation (RMSF) values obtained from CABS-flex 3.0 simulations, as indicated by the color scale. (C) Residue-wise RMSF profiles of WT (blue) and Q60P (red) SNX27 PDZ domains derived from CABS-flex 3.0 simulations initiated from the corresponding AlphaFold3-predicted structures. Q60P exhibited increased predicted structural fluctuations in the Ser-62-containing β2-β3 loop. Higher RMSF values represent greater predicted local conformational flexibility.

## Supplementary Table

**Table S1.** Thermodynamic parameters for the binding of hOTULIN to rSNX27_PDZ_, either wild-type or phosphomutants, by ITC.

| **Syringe** | **Cell** | ***K<sub>d</sub>* (**n**M)** | ***ΔH*<br>(kcal/mol)** | ***ΔG*<br>(kcal/mol)** | ***-TΔS*<br>(kcal/mol)** |
|---|---|---|---|---|---|
| hOTULIN | rSNX27<sub>PDZ</sub> WT | 87.85 ± 6.15 | -19.25 ± 1.20 | -9.63 ± 0.04 | 9.62 ± 1.11 |
| hOTULIN | rSNX27<sub>PDZ</sub> S51A | 84.60 ± 1.27 | -19.05 ± 0.21 | -9.65 ± 0.01 | 9.39 ± 0.14 |
| hOTULIN | rSNX27<sub>PDZ</sub> S51D | 88.75 ± 4.60 | -18.55 ± 0.35 | -9.62 ± 0.03 | 8.94 ± 0.31 |
| hOTULIN | rSNX27<sub>PDZ</sub> S62A | 72.40 ± 1.98 | -19.10 ± 0.71 | -9.74 ± 0.01 | 9.35 ± 0.66 |
| hOTULIN | rSNX27<sub>PDZ</sub> S62D | 146.50 ± 12.02 | -19.05 ± 0.21 | -9.33 ± 0.04 | 9.72 ± 0.12 |

All experiments were performed 2 times. Data are presented as mean ± SD.

## Notes

### Competing Interest Statement

The authors have declared no competing interest.

